# Netan links multi-omics sample topology to molecular feature networks

**DOI:** 10.64898/2026.12.18.775324

**Authors:** Boris Minasenko, Gary W. Miller, Randolph R. Singh, Dean P. Jones, Shuzhao Li, Xin Hu, IndiPHARM Consortium

**Affiliations:** Gangarosa Department of Environmental Health, Rollins School of Public Health, Emory University, Atlanta, GA, USA; Division of Pulmonary, Allergy, Critical Care and Sleep Medicine, Department of Medicine, Emory University School of Medicine, Atlanta, GA, USA; Department of Environmental Health Sciences and Center for Innovative Exposomics, Mailman School of Public Health, Columbia University, New York, NY, USA; Clinical Biomarkers Laboratory, Division of Pulmonary, Allergy, Critical Care and Sleep Medicine, Department of Medicine, Emory University School of Medicine, Atlanta, GA, USA; The Jackson Laboratory for Genomic Medicine, Farmington, CT, USA; Department of Immunology, University of Connecticut School of Medicine, Farmington, CT, USA

## Abstract

High-dimensional omics data encode two interconnected forms of organization: relationships among molecular features and relationships among individuals. Existing integration approaches emphasize one structure or summarize variation in a low-dimensional space, obscuring the molecular features that distinguish neighboring individuals across phenotypic boundaries. *Netan* builds sample graphs from individual or combined assays and maps phenotypic metadata onto the resulting neighborhoods. Graph-conditioned feature ranking then prioritizes features whose values are similar along edges within phenotypic groups and differ along edges that cross group boundaries. Shortlisted features can be used to rebuild the sample graph or infer a molecular network with within- and cross-assay associations. Across four human multi-omics datasets, *Netan* uncovered reproducible sample organization through autotuning and topology evaluation, identified features associated with cohort structure, distinguished assay-specific clinical patterns and characterized molecular associations within demographic strata. *Netan* therefore provides a unified framework that enables analysis to move seamlessly between sample-level heterogeneity and molecular feature organization, rather than treating these as separate analytical problems.

## Introduction

Biological organization is fundamentally relational. The phenotype of a cell, an organ, or a patient population emerges not from isolated components but from a structured web of relationships among them and the collective behavior of such systems ^1,2^. Decades of systems biology research code biological entities into network nodes with edges describing their physical, regulatory, biochemical or statistical relationships ^2-4^, and use graph properties such as communities, hubs, pathways ^5-7^ to reveal molecular pathways and targets associated with disease and exposures that are not visible from analyses of individual molecules alone ^3,7-12^.

A second, equally important network remains less investigated: the cohort itself, in which individuals are related by molecular similarity, phenotypic trajectory or therapeutic response. This type of network captures several central questions in precision medicine: Which patients share a molecular state? Which individuals respond similarly to an exposure or therapy? Can distinct clinical trajectories be resolved as communities within the network and explained by their molecular differences? Answering these questions requires moving between two levels of biological organization ^13,14^. A molecular association acquires biological meaning from the individuals in whom it is observed, and a pattern among individuals becomes interpretable when it can be traced to specific molecular measurements.

Modern multi-omics studies ^15 16 17 18 19 20^ make it possible to examine both levels among the same individuals, yet current computational frameworks capture only fragmented aspects of such organization ^21-23^. Weighted gene co-expression analysis (WGCNA) ^24^ and inference methods such as ARACNe ^25^ identify groups of features that vary together across a cohort; xMWAS ^26^ and DIABLO ^27^ identify cross-layer relationships but do not capture population variations; similarity-fusion methods ^14,28^ model relationships among individuals but do not resolve the molecular networks underlying those relationships. Methods in netZoo estimate molecular networks for individual samples and consolidate them into population-informed molecular networks ^29^. Multi-Omics Factor Analysis ^30,31^ describes axes of variation shared across assays or specific to an individual layer. These approaches capture important aspects of molecular or population structure, but an important distinction remains unresolved: how individual samples are positioned relative to one another within a heterogeneous cohort, and which molecular features explain that organization.

We therefore developed *Netan*, a graph-based framework for multiomics analysis that analyzes both levels of organization. *Netan* constructs sample graphs that describe relationships among individuals and feature graphs that describe molecular relationships within and across omic layers, while preserving modality-specific structure. This creates a bidirectional analytical framework, in which either of the sample-level and feature-level organization can drive the analysis. For example, the sample topology can discover the most important molecular features while molecular profiles can identify biologically meaningful patient subgroups.

*Netan* introduces a set of methodological advances for multi-omics analysis, including complementary measures of relatedness, automated graph construction and evaluation, and graph-conditioned feature ranking. If biological organization is relational, then biological importance should also be evaluated in relation to that organization. Therefore, *Netan* prioritizes molecular features according to how well they explain sample topology rather than solely by marginal association or predictive performance, providing a quantitative bridge between sample-level and feature-level networks. Across metabolomic, exposomic, transcriptomic, proteomic and clinical applications, we show that this framework can uncover population heterogeneity, relate emergent sample structure to clinical and phenotypic characteristics, and trace that structure to within- and cross-layer molecular relationships.

**Supplementary Table S1** compares the capabilities of selected network and multi-omics methods. Unlike other methods that choose between a network of individuals and a network of molecular features, *Netan* connects the two and uniquely combines within-layer and cross-layer omics relationships in a unified workflow.

### Netan resolves cohort structure in exposomics and metabolomics data

We first analyzed matched bile profiles from 54 patients with primary sclerosing cholangitis in the United States and Norway ^32^. The dataset paired largely unannotated LC–MS signals with identified environmental compounds measured by GC–MS. The distinct geographic origins provided a plausible, but not necessarily dominant, source of molecular heterogeneity arising from differences in environmental, dietary and demographic context, allowing us to test whether *Netan* could recover this population structure without using geography during graph construction.

Principal component analysis (PCA) showed substantial overlap between USA and Norway samples in both LC-MS and GC-MS feature spaces (**Fig. 2a**), indicating that this variation was not captured by low dimensional axes. We then constructed candidate sample graphs with *Netan’s* automated tuning searches across inference methods and construction parameters, evaluated in a three-dimensional objective space defined by separation, structure and stability, with group separation quantified based on agreement between the resulting graph organization and geographic labels (**Fig. 2b**). The highest-scoring candidate was a stacked random-forest sample graph generated using 320 trees with data-adaptive depth, retaining all 54 samples and achieving an overall score of 0.808 (structure score: 0.910, stability score: 0.721, and separation score: 0.772) (**Fig. 2c**).

**Fig. 1.**
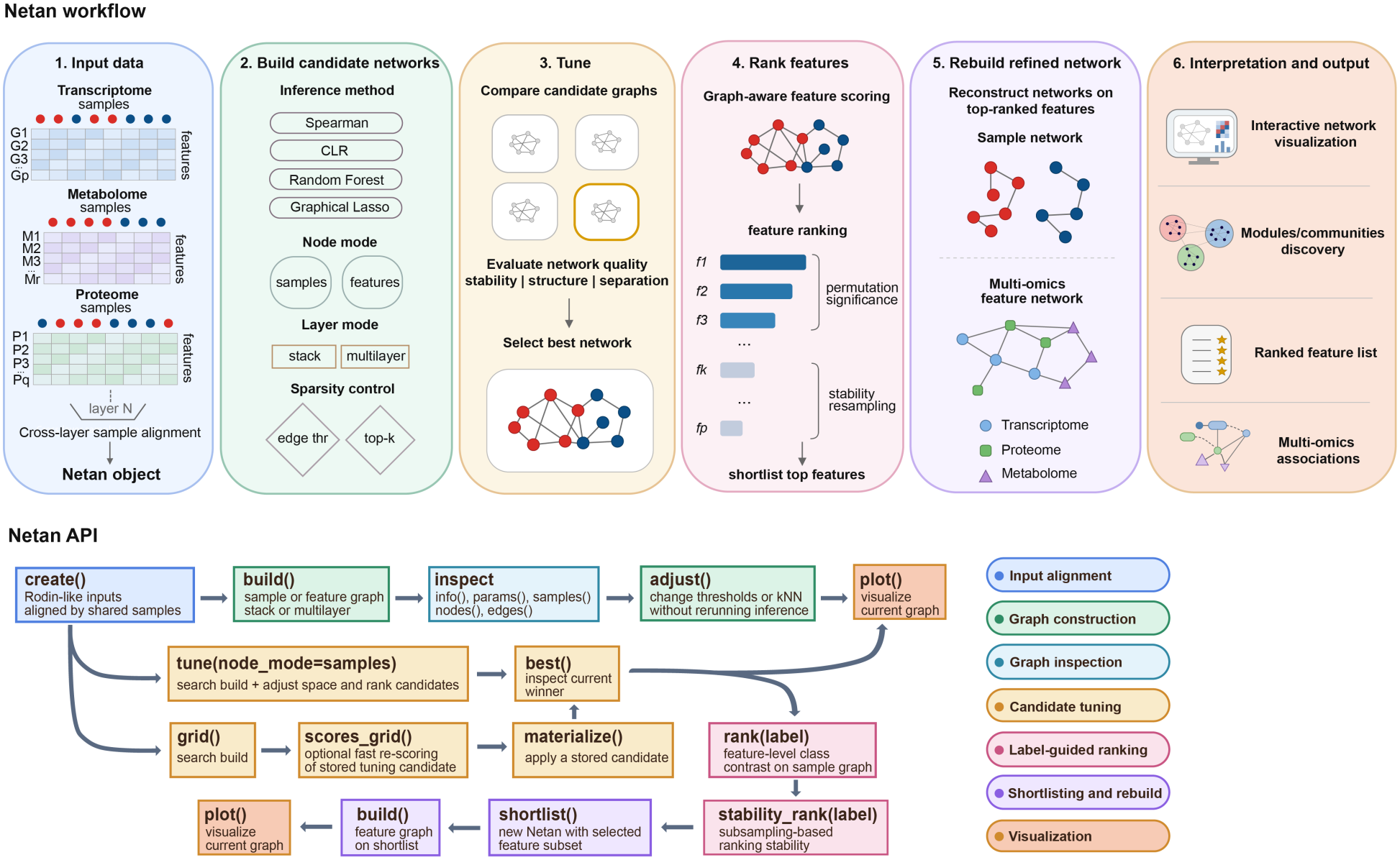
*Netan* workflow for network-based multi-omics analysis. *Netan* converts one or more aligned omics matrices into sample- and feature-level networks within a single analysis workflow. Input layers are aligned by shared sample identifiers and can be analyzed as stacked or multilayer data. Network construction supports complementary inference backends, including Spearman correlation, Context Likelihood of Relatedness (CLR), random-forest similarity and graphical lasso, followed by thresholding and optional sparsification. Candidate graphs are evaluated by structural quality, stability and optional label separation to select an optimized network. The selected graph can then be inspected, visualized and used for graph-conditioned feature ranking. Ranked features can be shortlisted to rebuild refined sample networks or to construct feature-level and cross-layer networks for biological interpretation.

**Fig. 2.**
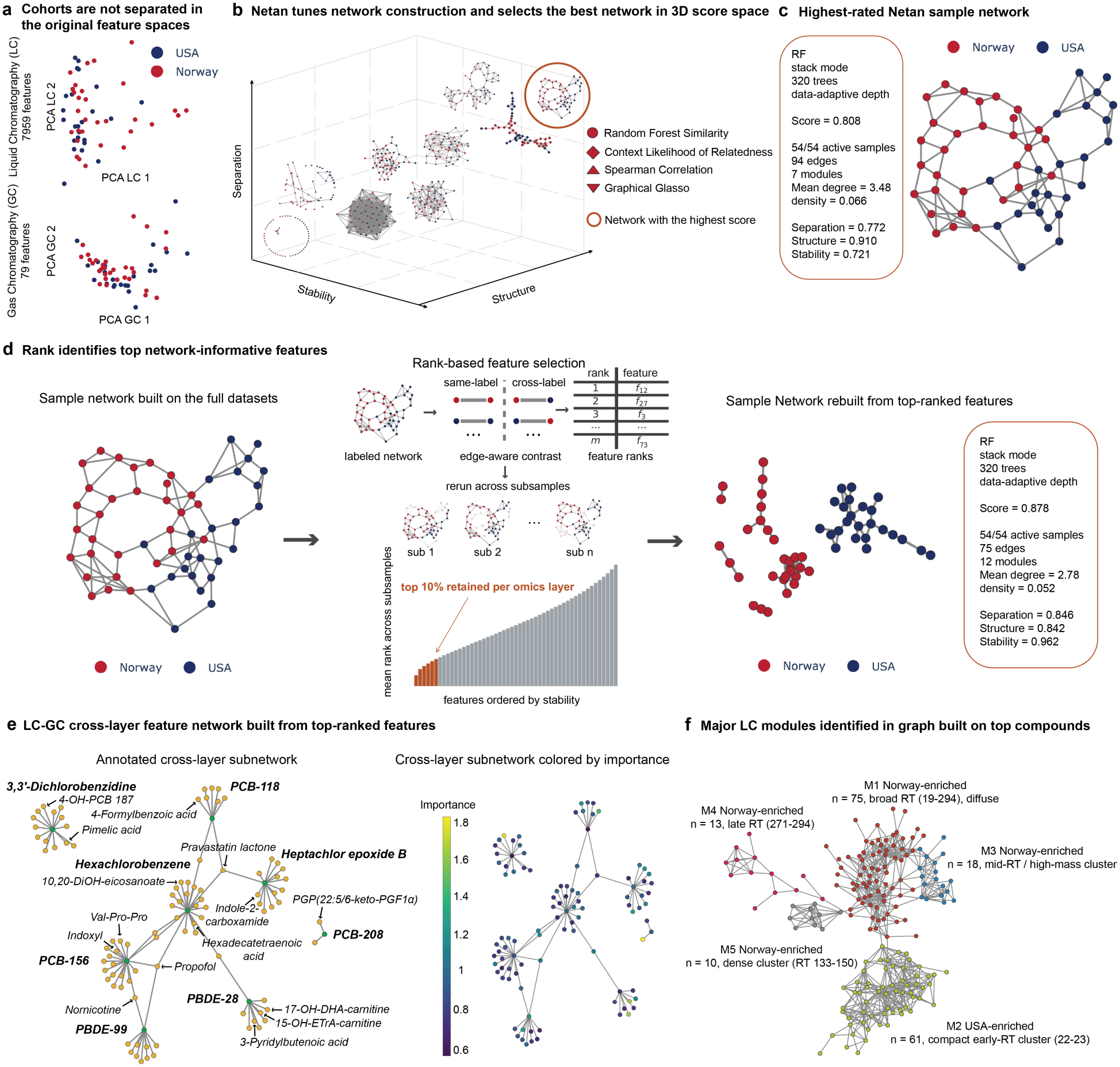
Graph-based network integration resolves sample- and feature-level structure in matched LC-GC metabolomics data. **a**. Principal Component Analysis (PCA) of aligned LC-MS and GC-MS profiles from USA and Norway cohorts, showing substantial overlap in both feature spaces. **b**. Automated tuning and evaluation of candidate sample graphs generated across inference and graph construction settings, presented in a three-dimensional score space defined by separation, structure and stability. **c**. Selected stacked random forest sample graph constructed from all LC-MS and GC-MS features. The graph retained all 54 samples and resolved two cohort-enriched regions. **d**. Graph-conditioned feature ranking using cohort labels. Features were ranked by their within- versus between-cohort variation across graph edges, assessed for stability by subsampling, and used to reconstruct the sample graph. **e**. Cross-layer feature network constructed from shortlisted features, showing an exposure-associated molecular neighborhood. **f**. LC-MS-specific feature graph showing five major modules with distinct cohort enrichment and retention-time patterns.

Next, we use *Netan’s* new feature selection function to rank features according to how their values align with the organization of the same graph and identifies features that can both explain the cohort structure and remain robustly important across resampling. Ranking was repeated after subsampling labeled nodes and extracting the corresponding subgraphs to assess stability, and the top 10% of features within each omics layer were retained (**Fig. 2d; Supplementary Table S2.1**).

The shortlisted features were then used to reconstruct and retune the sample graph. The rebuilt graph retained all 54 samples but produced a sparser, better-resolved graph (**Fig. 2d**), with increase of overall score to 0.878, increase of separation to 0.846, and stability to 0.962. Thus, the graph-conditioned ranking function in *Netan* identified a compact feature subset that measurably improved the robustness and reproducibility.

### Feature ranking links cohort structure to molecular associations

We then constructed feature graph to determine whether the shortlisted features formed interpretable associations across molecular modalities, where GC-MS compounds and LC-MS features were represented as molecular nodes (**Fig. 2e**).

The feature graph showed a prominent module centered on GC-MS detected halogenated environmental chemicals, connecting to lipid-related LC-MS features. Hexachlorobenzene was connected to a community of LC-MS features putatively annotated as sphingolipids and fatty acids. Notably several LC-MS nodes were connected to multiple GC-MS chemicals, showing that the cross-layer feature graph captures shared molecular associations.

Within each omics layer, the largest community of the LC–MS feature graph contained five major modules with different cohort enrichments and retention-time profile: M1 (Norway-enriched, 75 features) spanned a broad retention-time window (19 to 294 s); M2 (USA-enriched, 61 features) formed a compact early-eluting cluster (22-23 s); M3 (Norway-enriched, 18 features) comprised mid-retention-time, high *m/z* features; M4 (Norway-enriched, 13 features) covered late retention time (271 to 294 s); and M5 (Norway-enriched, 10 features) formed a dense cluster with retention times at 133-150 s (**Fig. 2f, Supplementary Table S2.1**).

As retention time and chemical annotations were added after graph inference, narrow elution windows in several modules provide chromatographic context for prioritizing unannotated features for follow-up. Under the same chromatographic conditions, similar retention times can arise from shared physicochemical properties. They can also reflect multiple signals from the same compound. Thus, *Netan* can be used to identify chemical patterns for prioritizing follow-up identification experiments.

### Graph-conditioned feature ranking links tumor topology to cross-omics immune programs

We next used paired transcriptomic and proteomic profiles from 104 lung adenocarcinomas spanning histological grades G1–G3 to test whether sample topology could guide molecular feature selection ^33^. *Netan* first constructed and optimized sample graphs from all 47,707 features without using tumor grade. The selected graph was structurally well organized and stable (structural quality, 0.935; stability, 0.954) but showed only modest post hoc agreement with histological grade (separation, 0.430; **Fig. 3a–c**). Layer-specific graphs differed in connectivity, with the transcriptome contributing substantially more sample relationships than the proteome (**Fig. 3b**).

**Fig. 3.**
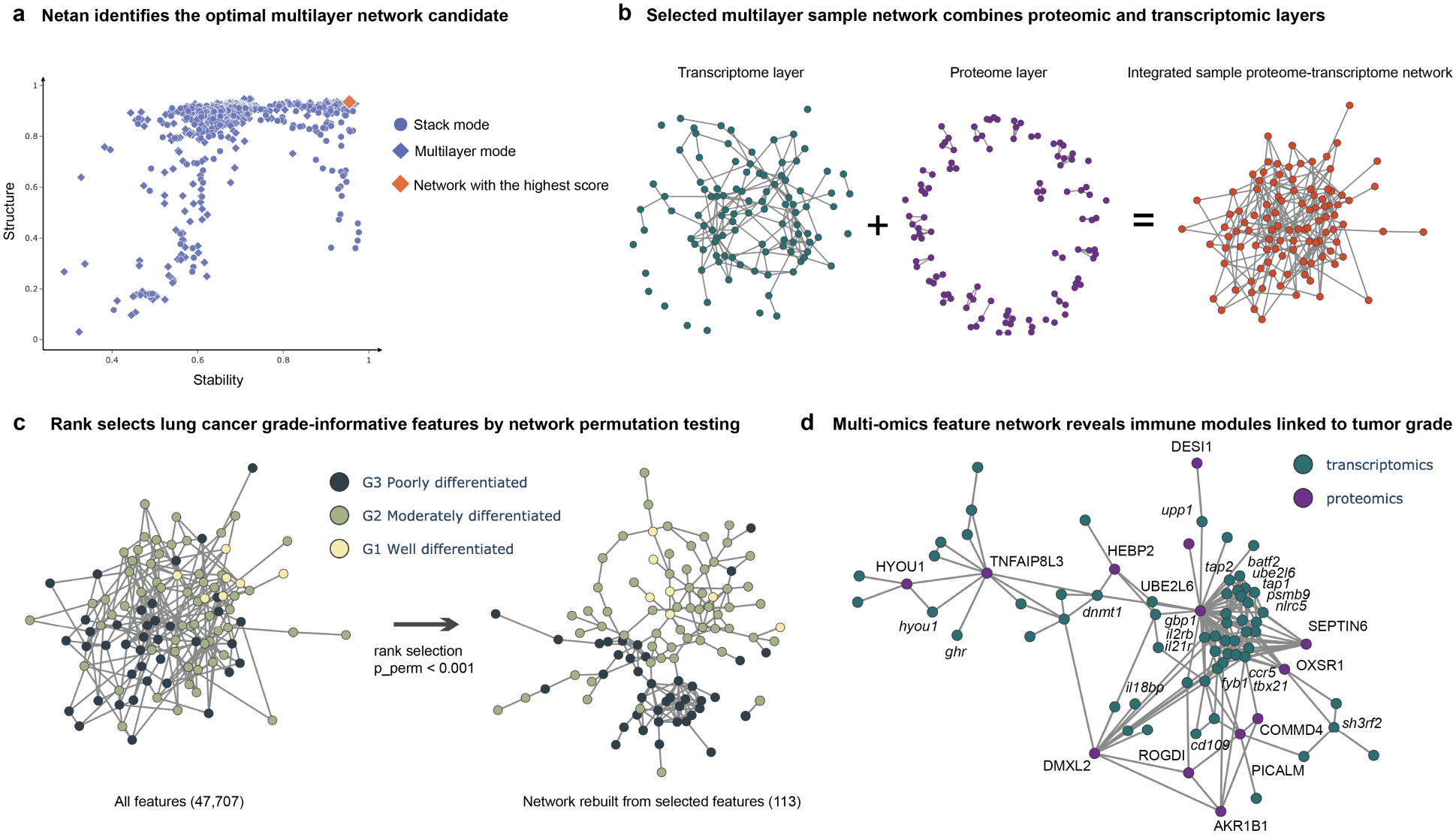
Multilayer proteome-transcriptome analysis identifies immune-associated molecular modules linked to lung cancer grade. **a**. Automated tuning of proteome–transcriptome sample graphs across stacked and multilayer integration modes. Candidate graphs were evaluated by structural quality and stability, and the highest-scoring multilayer graph was selected for downstream analysis. **b**. Selected multilayer sample graph integrating transcriptomic and proteomic relationships. Layer-specific graphs are shown alongside the unified proteome–transcriptome representation. **c**. Graph-conditioned ranking of molecular features associated with histological grade. From 47,707 transcriptomic and proteomic features, permutation testing identified 113 features at *p_perm* < 0.001. Reconstruction using these features produced clearer organization of G1 well-differentiated, G2 moderately differentiated, and G3 poorly differentiated tumors. **d**. Cross-omics feature graph constructed from the 113 selected features. Transcript and protein nodes formed an immune-associated network containing modules related to interferon response, antigen processing and presentation, and immune signaling.

We next introduced histological grade at the feature-ranking stage and asked which molecular measurements best explained grade-associated boundaries within the previously inferred sample topology. Graph-conditioned ranking identified 113 features at a nominal permutation threshold of (*P*<0.001), comprising 97 transcripts and 16 proteins (**Fig. 3c; Supplementary Table S2.2**). Reconstructing the sample graph from these features retained all 104 tumors and increased grade separation from 0.430 to 0.667 while increasing local parameter stability from 0.954 to 0.994.

To determine whether this improvement simply reflected phenotype-driven dimension reduction, we constructed matched-size graphs using features selected by one-way ANOVA, random-forest classification, logistic regression and PLS-DA. Graph-conditioned ranking produced the strongest combined grade separation, structural quality and stability among the tested approaches (**Supplementary Table S3**). Thus, features prioritized according to their relationship with sample topology retained phenotype-associated organization more effectively than features selected primarily by marginal group differences or predictive performance.

We then moved from the sample graph to the molecular scale by constructing a multi-omics feature graph from the same 113 topology-ranked features. The largest connected community centered on interferon (IFN) signaling and antigen processing. Protein nodes showed heterogeneous grade-associated patterns rather than uniform activation (**Supplementary Fig. S1**). The same network showed a predominant MHC class I antigen processing and presentation signal **(Fig. 3d**). NLRC5 (NLR family CARD domain containing 5) is an IFNγ-inducible master transcriptional regulator of MHC class I machinery ^34 35^. TAP1/2 (transporter associated with antigen processing 1 and 2) transports cytosolic peptides into the endoplasmic reticulum for MHC class I presentation ^36^ and PSMB9 (Proteasome Subunit Beta Type-9) is a catalytic component of the immunoproteasome generating peptides for MHC class I presentation.

Notably, a recent lung-aging study independently identified persistent IFNγ signaling and immunoproteasome activity as features of aged alveolar epithelial cells, with attenuation of this axis partially restoring alveolar epithelial regenerative capacity ^37^. Thus, features selected according to their relationship with tumor sample topology converged on a coherent cross-omics immune program rather than a collection of independent grade-associated markers. This analysis therefore illustrates the two-scale design of *Netan*: sample topology provides the context for feature prioritization, and the prioritized features can subsequently be examined as a molecular network to identify the biological relationships underlying that population structure.

### Post hoc metadata mapping reveals layer-specific clinical drivers

When connecting sample topology to molecular features, a reverse strategy can be used in *Netan* to identify which clinical characteristics best align with an independently constructed molecular topology. In 128 hospitalized patients from the Overmyer cohort ^38^, sample graphs were constructed and tuned using molecular measurements, after which clinical and demographic variables were mapped onto the resulting topologies. We quantified this alignment using assortativity, a metric ranging from -1 to 1, with higher positive values showing greater similarity in clinical characteristics among connected samples.

Different omics layers captured distinct dimensions of clinical heterogeneity (**Fig. 4a,b**). COVID-19 status aligned most strongly with the proteomic graph, followed by the integrated, lipidomic and metabolomic sample graphs. In contrast, the lipidomic graph showed the strongest alignment with mechanical ventilation and ICU admission, whereas the metabolomic graph showed the strongest association with pre-enrollment replacement therapy. These layer-specific patterns were consistent with findings from the original study, in which Overmyer et al. reported extensive COVID-associated changes in plasma proteins and substantial lipid perturbations with increasing disease severity. They also identified replacement therapy as a potential influence on circulating citrate, providing a plausible clinical link to the metabolomic topology.

**Fig. 4.**
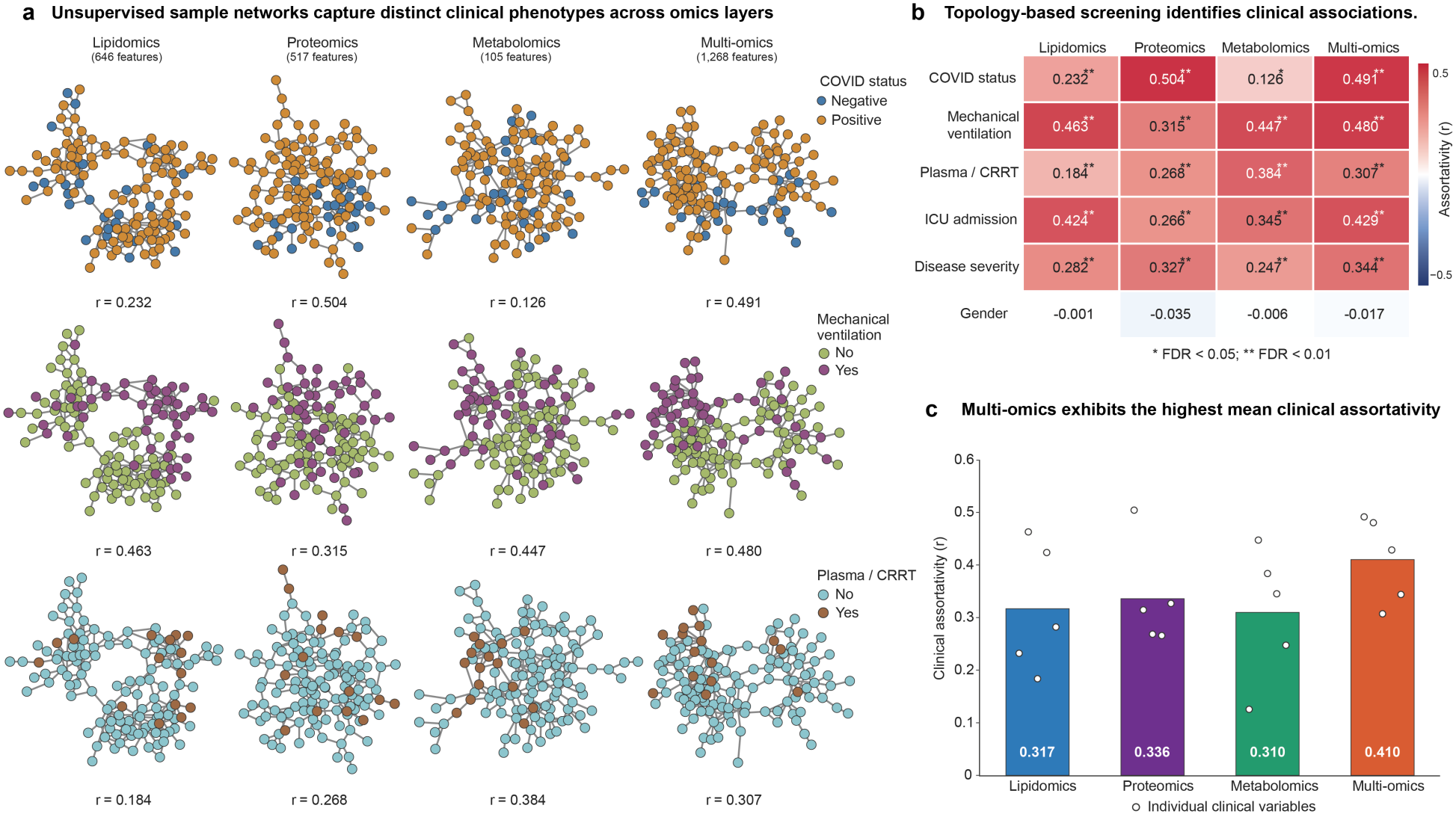
Plasma multi-omics sample graphs resolve distinct clinical patterns in hospitalized patients. **a**. Sample graphs constructed from lipidomic, proteomic and metabolomic profiles of 128 patients, shown alongside the integrated multi-omics graph. Each row shows the same four graphs colored by COVID-19 status, mechanical ventilation, or receipt of plasma or continuous renal replacement therapy (CRRT) before enrollment. **b**. Assortativity of six clinical characteristics across the four sample graphs. COVID-19 status showed the highest assortativity in the proteomic graph, whereas mechanical ventilation and intensive care unit admission showed the highest assortativity in the integrated graph. Asterisks indicate permutation-based significance after correction for multiple testing (*FDR < 0.05, **FDR < 0.01). **c**. Mean assortativity across the five clinical variables associated with sample graph structure. Points represent individual variables. The integrated graph had the highest mean assortativity.

Integration of all three molecular layers provided the broadest representation of clinical heterogeneity, with the strongest alignment for mechanical ventilation, ICU admission and disease severity and the highest mean assortativity across the five evaluated clinical characteristics (**Fig. 4c**). Integration was not uniformly superior, however: COVID-19 status had highest assortativity with proteomics alone, and replacement therapy with metabolomics alone. Sex showed little assortativity across all graphs (**Supplementary Fig. S2**).

This case study illustrates a complementary use of *Netan*: molecular topology can first be discovered without phenotype labels and then interrogated against clinical metadata to identify which external characteristics align with the emergent organization and which omics layers carry that information most strongly. This creates a general workflow of topology discovery, post hoc metadata screening and, when a phenotype of interest emerges, graph-conditioned ranking of the molecular features that explain that organization.

### Stratified network analysis reveals sex-dependent molecular organization of aging

We next tested whether *Netan* could compare molecular organization across predefined biological strata. Using paired plasma and 24-h urine metabolomic profiles from the KarMeN cohort, we stratified participants by sex before network construction and generated separate stacked random-forest sample graphs for 97 men and 94 women. Both full-feature graphs retained all samples but showed little assortativity by age group (**Fig. 5a**). Reconstructing the sample graphs from feature ranking within men and within women modestly increased age-group assortativity in both sexes (**Supplementary Fig. S3**).

**Fig. 5.**
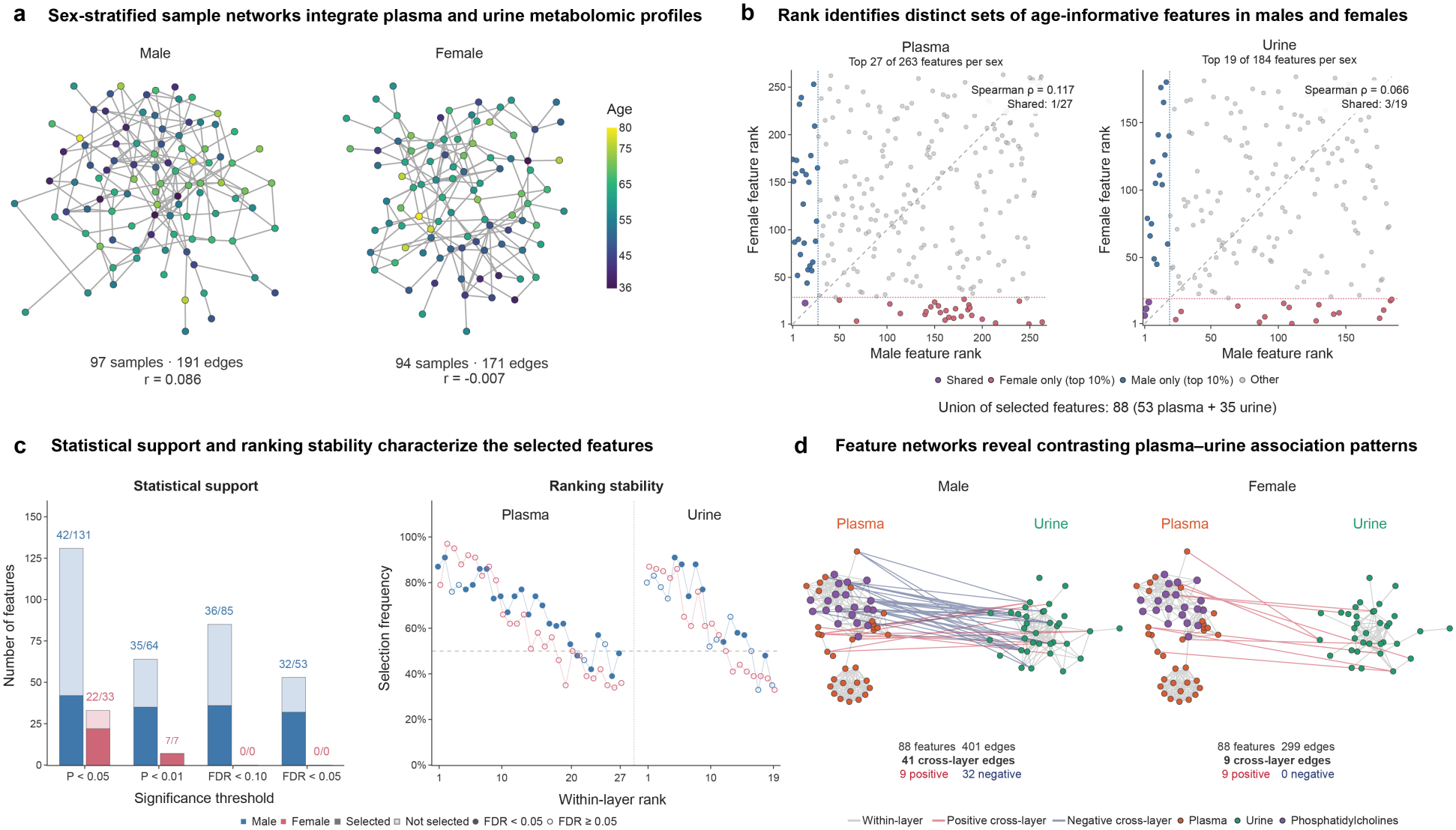
Sex-stratified analysis identifies age-associated metabolomic features and distinct plasma–urine association patterns. **a**. Sample graphs integrating matched plasma and urine metabolomic profiles from 97 men and 94 women in the KarMeN cohort. Nodes represent participants and are colored by age. **b**. Graph-conditioned ranking of plasma and urine features by age within each sex. The top 10% of features in men and women shared one of 27 plasma features and three of 19 urine features, yielding 88 distinct features across both groups. **c**. Statistical support and ranking stability of the shortlisted features. Bars show how many features met each significance threshold and how many of these were shortlisted. Selection frequencies across subsamples are shown in rank order within each biofluid. **d**. Sex-specific feature graphs constructed from the same 53 plasma and 35 urine features. Plasma phosphatidylcholines (purple nodes) accounted for 26 of the 41 plasma–urine edges in men and four of the nine in women. The male graph included 32 negative plasma–urine associations, among them correlations between plasma phosphatidylcholines and urinary organic acids. All nine plasma–urine associations in the female graph were positive.

The shortlisted feature rankings showed little concordance between men and women in either plasma (Spearman |ρ| =0.117) or urine (|ρ| =0.066). Of the 27 plasma and 19 urine features shortlisted in each sex, only one plasma feature and three urine features were shared (**Fig. 5b; Supplementary Table S2.3**). The male shortlist included plasma choline and urinary sedoheptulose and creatinine, all previously identified as age predictors in men in the original KarMeN analysis ^39^. Permutation testing identified 53 age-associated features at FDR <0.05 in men, including 32 of the 46 shortlisted features, whereas none of the shortlisted features in women remained significant after FDR correction. Nevertheless, 38 shortlisted features in men and 30 in women were selected in at least half of the resampled feature ranking analyses, indicating reproducible feature prioritization.

We next asked whether these differences in feature ranking were accompanied by differences in molecular relationships across biofluids. To enable a direct comparison, separate male and female feature graphs were constructed using the same union of 88 selected features (53 plasma and 35 urine; **Fig. 5d**). The male network contained 401 edges compared with 299 in women and showed greater cross-biofluid connectivity, with 41 plasma–urine associations in men and nine in women at (|ρ| ≥ 0.30). All nine cross-layer associations in women were positive, whereas the male network additionally contained 32 inverse plasma–urine relationships.

Plasma phosphatidylcholines accounted for 26 of the 41 cross-biofluid edges in men and four of nine in women. For example, plasma acyl-alkyl phosphatidylcholine C36:5 was inversely associated with urinary erythronic acid (ρ =-0.426) and ribonic acid (ρ =-0.407) in men. In women, the cross-biofluid network contained a smaller PC–monoamine module that positively links plasma PC ae C42:2 to urinary homovanillic acid and 5-hydroxyindoleacetic acid, two major products of dopamine and serotonin metabolism, respectively. Consistent with this sex dependence, phosphatidylcholines were among the lipid classes whose age associations differed most frequently between men and women in the independent GOLDN cohort ^40^. This case study shows how stratified *Netan* analysis can reveal how one biological variable affects the association of another, both in sample organization and in the molecular relationships linking features within and across omics layers.

## Discussion

We developed *Netan* to connect two complementary levels of organization in multi-omics data: relationships among individuals and relationships among molecular features. These levels can be analyzed independently but are linked through graph-conditioned feature ranking. Across four applications, we demonstrate complementary workflows enabled by this design: In a discovery workflow, sample graphs are inferred from molecular data alone, and clinical or demographic metadata are overlaid afterward to reveal which external variables best correspond to the emergent topology. In a phenotype-guided workflow, a selected variable is used to rank molecular features by how well they explain that topology, and those features can then be carried forward into a feature graph or used to reconstruct the sample graph. The lung cancer analysis illustrates the two-scale design of the framework: tumor sample topology was used to prioritize grade-associated molecular features, which were then carried forward into a cross-omics feature network that resolved an immune-centered program. Thus, *Netan* enables analysis to move between sample-level heterogeneity and molecular organization instead of treating them as separate analytical problems. This framework rests on the premise that the biological relevance of a molecular feature is determined not only by its individual association with a phenotype but also by its contribution to the organization of the system.

Graph topology is not simply a visualization of an otherwise independent statistical analysis, but an analytical object. This distinction motivates how *Netan* constructs and evaluates networks. A graph obtained under a single association model or parameter setting can appear compelling while remaining sensitive to arbitrary parameter choices. Two-dimensional layouts can be further deceptive because node positions are algorithmically determined rather than directly observed quantities ^41,42^. *Netan* systematically searches across graph-construction strategies and parameters, evaluating candidate graphs based on structural quality, local stability, and optionally, phenotype separation. This strategy reduces dependence on any single parameterization and provides a robust topological foundation for downstream interpretation.

The value of jointly examining sample and molecular organization has been recognized in approaches as *biclustering*, which identifies subsets of samples and features with coherent patterns ^43^. *Netan* builds on this principle but preserves the granularity of the sample-to-sample relationships and retains local neighborhoods, boundaries, and intermediate states. Graph-conditioned feature ranking connects the two scales of organization by defining what we term *organizational importance*: the extent to which a molecular feature helps explain the relative positions and relationships of samples in the inferred topology. As such, the features most informative of how individuals are organized across molecular states need not be those showing the largest individual differences between predefined groups ^11,13,14^. Stratified analysis extends this principle by identifying features that contribute to within-group heterogeneity and examining how their molecular relationships differ across groups.

Untargeted HRMS presents a particularly useful application for *Netan*. The many unidentified features remain a challenge for data interpretation. *Netan* allows unknown features to be prioritized and then interpreted through their positions within feature-network neighborhoods. In the PSC analysis, several largely unannotated LC–MS features clustered with identified polyhalogenated contaminants and lipid-like molecules. Given the lipophilicity and bioaccumulation of many polyhalogenated compounds in marine food webs and the importance of polyunsaturated lipids in fish-rich diets^44-47^, this pattern raises the possibility of a shared dietary exposure context underlying part of the geographic structure observed between the Norwegian and US cohorts. This interpretation remains provisional because most LC–MS features are not yet structurally identified, but it illustrates how cross-platform network context can generate testable hypotheses and prioritize unknown signals for targeted MS/MS and authentic-standard confirmation.

Several limitations remain. As with all data-driven approaches, feature network edges are model-dependent relationships and should not be interpreted as direct molecular interactions or causal links. Although Netan evaluates structural quality and stability across alternative graph-construction choices, biological validation remains necessary. Graph-conditioned ranking reduces sensitivity to class imbalance through normalized within- and between-group contrasts and repeated subsampling as shown in the lung tumor dataset, but performance in cohorts with diverse sizes of subgroups requires further evaluation. Likewise, the present benchmarks compare *Netan* with selected representative feature-selection approaches rather than every available multi-omics method.

A future extension is to position newly recruited samples within an established reference topology. This would allow incoming or longitudinal samples to be related to existing molecular neighborhoods and potentially tracked as they move through molecular state space during disease progression or treatment. Such an extension could move *Netan* from retrospective discovery toward prospective monitoring based on the direct links between patient position and the molecular features defining the reference topology.

## Methods

### Overview of the Netan framework

The *Netan* workflow consists of six modular steps that compute association matrices, generate large-scale candidate networks, apply automated, iterative parameter tuning, and select graph-conditioned features to construct an optimized network (**Fig. 1**). Association matrices are determined independently before sparsification, multilayer integration and optimization, and this decoupling avoids recomputing and allows comparison of different inference methods and omics configurations within a common framework. *Netan* therefore supports scalable, reproducible, and data-driven network discovery across multiple omics modalities.

### Benchmark datasets

*Netan* was evaluated using four previously published human multi-omics datasets: The high-resolution mass spectrometry (HRMS) data comprising metabolomics and exposomics measured in bile from patients with primary sclerosing cholangitis ^32^. The analyzed dataset contained 54 matched samples from two geographic cohorts, including 24 samples collected from Mayo Clinic, USA, and 30 samples from Oslo University Hospital, Norway. Collected bile samples were profiled by liquid chromatography (LC)-MS and gas chromatography (GC)-MS using Thermo Scientific Q Exactive HF and Q Exactive GC instruments, respectively. LC-MS data was acquired by reverse phase chromatography (C18) coupled with negative electrospray (ESI) mode. For *Netan*, processed LC-MS and GC-MS feature tables were filtered and aligned by sample identifier, yielding 7,959 LC-MS features and 79 GC-MS identified environmental contaminants. To evaluate biological interpretability, unannotated LC-MS features were putatively annotated by searching against the Human Metabolome Database (HMDB) using their accurate mass-to-charge ratio (*m*/*z*) within a tolerance of 5 ppm and considering the [M-H]^-^, [M-2H]^2-^, [M+Cl]^-^, and [M+CH_3_COO]^-^ adducts ^48^.

The second example is publicly available CPTAC lung adenocarcinoma proteogenomic dataset 33. For *Netan*, tumor transcriptomic and proteomic matrices were matched by CPTAC sample identifier and restricted to tumor samples with both molecular layers and available histological grade labels. The final analyzed dataset contained 104 tumor samples, including 7 G1, 58 G2 and 39 G3 tumors, and 47,707 transcriptomic/proteomic features.

The third example uses the plasma lipidomic, proteomic and metabolomic profiles by Overmyer et al ^38^. The analyzed cohort included 128 hospitalized patients, 102 were positive for COVID-19 and 26 were negative. Published normalized abundances were averaged across replicate measurements and matched by patient identifier, yielding 646 lipids, 517 proteins and 105 annotated metabolites. We evaluated assortativity on layer-specific and integrated sample graphs to examine how clinical data (e.g., COVID-19 status, mechanical ventilation, plasma or continuous renal replacement therapy (CRRT) before enrollment, intensive care unit (ICU) admission, disease severity and gender) explains the network structure. Severe disease was defined as ≤26 hospital-free days through day 45 among COVID-19-positive patients.

The fourth example examines age-related, sex-dependent features in paired biofluids. We used plasma and 24-h urine metabolomic profiles from the Karlsruhe Metabolomics and Nutrition (KarMeN) study ^39^. The analyzed dataset included 97 men and 94 women aged 36–80 years and contained 263 plasma and 184 urine features identified or putatively annotated in the source study. We constructed sample graphs and ranked features separately for men and women using age groups of 36–49, 50–64 and 65–80 years.

### Data input and sample alignment

*Netan* accepts one or more processed omics datasets, each represented by a feature matrix and matched sample metadata. For multilayer analyses, *Netan* identifies sample identifiers shared across all datasets, restricts each feature matrix to the common sample set, and reorders samples to ensure identical alignment across all layers. Data preprocessing and input handling are implemented using *Rodin* ^49^, our previously published Python library.

### Association matrices and rank normalization

For each layer, or for a stacked multilayer matrix generated by concatenating aligned feature matrices, *Netan* first computes a symmetric raw association matrix *W*_*raw*_ with its diagonal set to zero and then takes the absolute values to obtain a magnitude matrix *W*_*abs*_ = |*W*_*raw*_|. Because different inference methods produce fundamentally different score distributions, direct comparison of raw magnitudes is not meaningful. *Netan* thus rescales the matrix as follows: The upper triangle of *W*_*abs*_ contains *M* = *n*(*n* − 1)/2 unique off-diagonal pairs; each is ranked, and the rank is rescaled as:

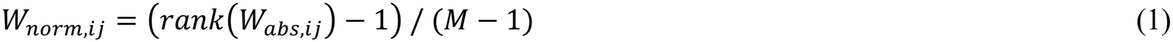

The strongest association maps to 1, the weakest to 0.

This design preserves the original method-specific scores while providing a unit-free scale for edge selection and comparison of the resulting graphs. Normalized thresholds can therefore be interpreted consistently and used to retain a specified number or proportion of edges, which allows graphs inferred from fundamentally different statistical models to be evaluated on a common scale.

### Adaptive graph sparsification

Every possible pair of nodes has a score in an association matrix and only the strongest relationships should be retained to reveal interpretable network structure, a process known as graph sparsification. *Netan* applies an association-weight threshold followed by optional neighborhood pruning to produce a sparse and interpretable network. Users can specify the threshold directly, or allow *Netan* to automatically choose one, where it identifies the sparsest graph that preserves a target fraction *q* of active nodes (defined as nodes with at least one retained edge). This criterion maximizes sparsity while maintaining sample representation, removing weak associations without unnecessarily excluding nodes from the network:

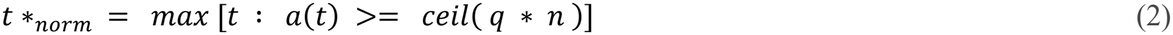

where *a*(*t*) is the number of nodes retaining at least one edge at threshold *t*. The default target is *q* = 0.95, targeting at least 95% of nodes with one or more retained edges.

Optional neighborhood pruning using a k-nearest-neighbor (kNN) filter can limit local excessive connectivity by retaining only its *k* strongest edges for each node: an edge is retained if either endpoint ranks the other among its top *k* neighbors. To avoid over-pruning the already sparse graphs while reducing redundant local connectivity in dense graphs, *Netan* adapts *k* to the observed graph density using the mean node degree *d*: If the graph is already sparse, no kNN filter is applied (i.e., 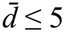, or at most 12 active nodes with 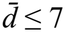); otherwise, 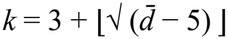, subject to additional caps based on the median active-node degree, the number of active nodes and a maximum of 10 neighbors. This procedure leaves already-sparse graphs untouched while gently pruning denser ones. Isolated nodes can optionally be reattached through their single strongest normalized edge, allowing graphs to preserve node representation while minimizing weak connections.

Because association estimation and graph sparsification are decoupled, thresholds and connectivity criteria can be varied and refined without recomputing the underlying association matrix. This substantially reduces computation and enables systematic evaluation of alternative graph structures.

### Sample graphs and feature graphs

Although sample graphs representing a population network and feature graphs representing a molecular network differ in what constitutes a node, both are constructed using the same inference, normalization and optimization framework. This shared architecture allows cohort organization and molecular organization to be analyzed using directly comparable graph operations. *Netan* supports two types of network graphs. In sample graphs, nodes represent individual samples and edges reflect overall similarity between their molecular profiles. These graphs can reveal cohort organization, including patient subgroups, exposure-related structure, treatment-associated molecular states, or heterogeneous clinical trajectories. In feature graphs, nodes represent molecular features and edges reflect coordinated variation across samples. These graphs can reveal molecular communities, mechanistic pathways, and cross-feature dependencies. Both modes use the same inference backend and sparsification logic within a unified framework, so cohort structure and molecular coordination can be studied in a single analysis.

### Multilayer integration

*Netan* offers two approaches for integrating multiple data layers. In stacked mode, aligned feature matrices from all molecular layers are concatenated along the feature dimension before association inference, yielding a single graph that represents either sample-level or feature-level relationships. In multilayer mode, a separate graph is constructed for each molecular layer before the layer-specific graphs are integrated to preserve modality-specific structure.

For multilayer *sample* graphs, each layer *l* produces its own association matrix and graph. These are combined using three complementary rules: a *fused* graph aggregates the layer-specific matrices element-wise using the mean, median, or maximum; a *consensus* graph keeps only edges supported by at least *n*_*min*_ layers; and a *union* graph retains all edges supported by at least one layer. These graphs capture different aspects of multilayer organization: fused graphs emphasize the overall integrated similarity structure, consensus graphs highlight relationships reproducible across layers, and union graphs retain layer-specific relationships that may be informative in only one modality.

For multilayer *feature* graphs, a separate within-layer graph is constructed for each molecular modality, with layer identifiers appended to feature names to distinguish features across layers. *Netan* then estimates cross-layer pairwise feature associations, producing a cross-layer graph for each modality pair. The within-layer and cross-layer edges are combined into a single integrated feature network that preserves both modality-specific and cross-omics dependencies.

### Association Inference backends

*Netan* supports complementary definitions of molecular association, ranging from monotonic and information-theoretic dependence to nonlinear predictive relationships and conditional dependence. The latter is estimated through sparse precision-matrix inference using graphical lasso and can be expressed as partial correlations between features conditional on the remaining measured variables. All enter the same normalization, sparsification and optimization pipeline, allowing direct comparison of graph topology across inference methods.

i. Spearman rank correlation estimates monotonic associations between node pairs and is robust to nonlinear monotonic relationships. It provides a simple correlation-based baseline comparable to weighted co-expression analysis ^50^.
ii. Context likelihood of relatedness (CLR) first estimates a symmetric mutual-information matrix using a kNN density estimator, then background-normalizes each entry into a *z* -score relative to its row-wise distribution:

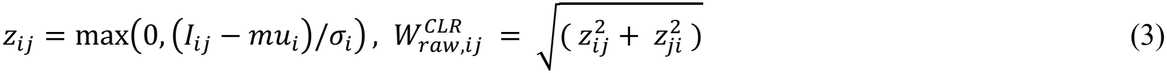

where *I*_*ij*_ is the mutual information between nodes *i* and *j*, and *mu*_*i*_ and *σ*_*i*_ are the mean and standard deviation of row *i* of the zero-diagonal mutual-information matrix. Symmetrizing as the Euclidean norm of the two directed z-scores follows the original CLR formulation ^51^. CLR captures nonlinear dependencies beyond monotonic correlation.
iii. Random-forest importance frames network inference as a series of supervised prediction problems following the GENIE3 strategy ^52^. Each node is predicted from all remaining nodes using an ensemble of extremely randomized trees (Extra Trees). The resulting directed feature-importance matrix is symmetrized by averaging the two directional values. This captures nonlinear and interaction-like dependencies not recoverable by pairwise statistics. The controlled hyperparameters are the number of trees and maximum tree depth.
iv. Graphical lasso fits a Gaussian graphical model by penalized maximum likelihood to obtain a sparse precision matrix, then converts it to partial correlations ^53^. Unlike marginal correlations or mutual information, partial correlations emphasize dependencies not explained by the remaining variables and typically yield sparser graphs. The regularization parameter *alpha* controls graph sparsity and adaptive regularization safeguards improve numerical stability.

### Community detection and graph annotation

After graph construction, connected components identify communities, and weighted Louvain clustering ^54^ resolves finer network modules. In sample graphs, community and module assignments are written back into the sample metadata table for each layer. In feature graphs, these assignments are stored as node attributes and included in node and edge exports. This annotation links graph-derived structure directly to downstream statistical analysis, visualization, and biological interpretation.

### Automated hyperparameter tuning

Rather than optimizing a single graph property, *Netan* automatically searches for parameters that produce graphs that are simultaneously well structured, locally stable, and biologically informative. To efficiently explore the parameter space, *Netan* uses a two-stage hyperparameter tuning strategy. The first stage performs a coarse search over inference methods, graph-construction settings, and sparsification parameters to generate candidate graphs. The second stage locally refines each candidate graph by evaluating nearby threshold and neighborhood settings on a parameter grid. Because association matrices (*W*_*raw*_, *W*_*abs*_, and *W*_*norm*_) are cached for each inference configuration, alternative sparsification settings can be evaluated without recomputing the underlying associations.

Candidate graphs are evaluated using an objective that combines interpretable community structure, robustness to small parameter changes, retention of active nodes, and, when available, agreement with known biological labels. All component and overall objective scores are scaled from 0 to 1, with higher values indicating greater graph quality.

The structural component favors modular graphs while avoiding excessive sparsity or density:

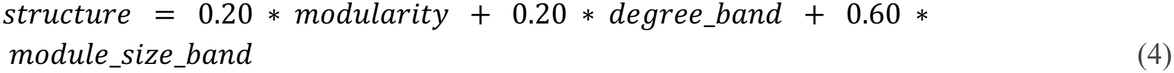

The stability component measures edge-set overlap and module-label agreement across neighboring parameter settings.

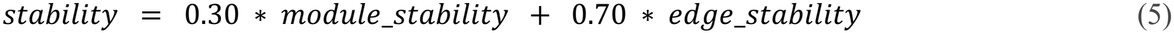

where *modularity* measures how strongly edges are concentrated within detected modules,

*degree_band* evaluates graph connectivity based on the mean degree of active nodes, *module_size_band* evaluates module size based on the mean number of active nodes per detected module, *active_fraction* is the proportion of nodes with at least one edge, *edge_stability* is the mean Jaccard overlap of edge sets and *module_stability* is the mean normalized mutual information of module-label assignments across neighboring candidates in the local refinement neighborhood.

For unlabeled data, the objective combines structure, stability, and the fraction of active nodes:

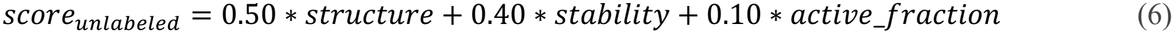

When an external class label is provided, a label-separation component is added:

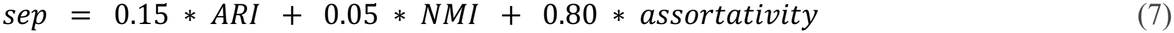

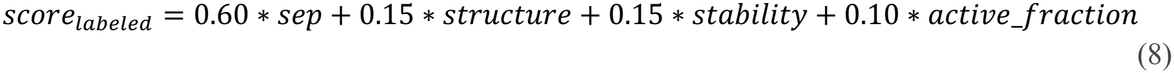

where *ARI* is the adjusted Rand index between detected module assignments and external labels, *NMI* is normalized mutual information between modules and labels, and *assortativity* measures the tendency of nodes connected by an edge to share the same class label. Negative ARI values are set to zero, and assortativity is rescaled to [0, 1] before scoring.

Thus, these objectives enable automated selection of graph-construction parameters that balance structural quality, robustness, and biological interpretability, thereby reducing manual tuning and supporting reproducible graph construction.

### Graph-conditioned feature ranking

*Netan* introduces a graph-conditioned definition of feature importance. The Feature Ranking function identifies molecular features whose values best explain the organization of an inferred sample graph. Conventional feature selection ranks variables according to their statistical association with an outcome. In contrast, *Netan* ranks features according to how well they explain the organization of the inferred network. Specifically, a feature receives a high score when neighboring samples within a class have similar values but neighboring samples across class boundaries differ substantially:

For a feature *f*, each edge (*i, j*) contributes a weighted squared difference 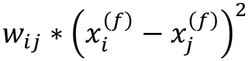 where *w*_*i*_*j* is the edge weight. Features can optionally be standardized before scoring. Letting 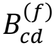 be the weighted mean squared difference across edges connecting the two classes *c* and *d*, and 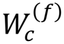 the weighted mean squared difference across edges within class *c*, the multiclass score is defined as:

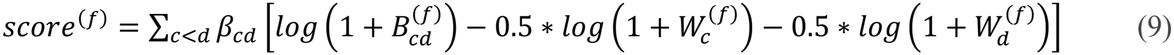

Pair weights compensate for differences in class size and graph support so that no single class comparison disproportionately affects the final score:

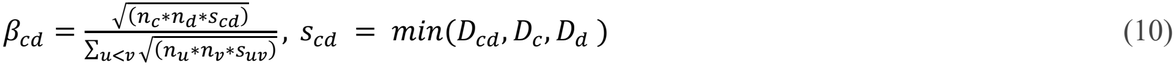

where *n*_*c*_ is the number of labeled nodes in class *c, D*_*cd*_ is the total edge weight between classes *c* and *d*, and *D*_*c*_ is the total within-class edge weight for class *c*. The support term *s*_*cd*_ downweights class pairs that are poorly represented, either between or within classes.

Empirical significance is estimated by permuting sample labels on the fixed graph and adjusted p values are computed using Benjamini-Hochberg false-discovery-rate correction ^55^. Note that in the binary case, equation (9) reduces to a single between-versus-within contrast. If no class pair meets the support requirements, scoring falls back to a pooled within-versus-cross contrast on the same edge differences.

To assess the reproducibility of graph-conditioned feature rankings, *Netan* holds the inferred graph fixed and repeatedly subsamples the labeled nodes. For each iteration, the corresponding induced subgraph is extracted, and the feature-ranking procedure is rerun. By keeping the underlying graph unchanged, this procedure measures the robustness of feature rankings to variation in the labeled sample set rather than to uncertainty in graph reconstruction. For each feature, *Netan* reports its selection frequency, defined as the proportion of iterations in which a feature appeared among the top *m* features (*m* = 20 by default), together with its mean and median rank, mean score, and score variability across iterations. These metrics quantify feature robustness conditional on the inferred graph structure.

### Graph-conditioned feature shortlisting and iterative network reconstruction

The network reconstruction module returns a new *Netan* container restricted to top-ranked or stability-selected features. Features can be selected using a rank cutoff, score threshold, FDR-adjusted p-value, or stability frequency, either globally or within an individual molecular layer. The shortlisted container preserves sample alignment across layers, allowing the reduced dataset to be rebuilt, tuned, and analyzed independently. This creates a closed-loop workflow in which an optimized sample graph identifies features that explain its biological organization, and those features are then used to reconstruct and retune a more focused downstream network. This direct link between graph-conditioned feature discovery and multilayer network reconstruction enables iterative refinement of both sample- and feature-level organization.

### Implementation and availability

*Netan* is implemented as an open-source Python package. Its public API is organized around a central analysis class, with graph construction, feature ranking, hyperparameter tuning, and visualization implemented in dedicated modules. The CLR and random-forest inference backends support column-wise parallelization, and association matrices are cached across sparsification settings to avoid redundant computation. Networks are represented as NetworkX graph objects with associated node and edge attributes. Results can be exported as node and edge tables, Rodin-linked objects, or interactive network visualizations.

## Data availability

The datasets analyzed in this study were obtained from previously published studies.

## Code availability

Source code is available at https://github.com/BM-Boris/netan. The Python package is distributed through PyPI and can be installed using *pip install netan*. The web-based implementation application is available at https://netan.io, and documentation is provided at https://minasenko.com/netan.

## Members of the IndiPHARM Consortium

Members of the IndiPHARM Consortium at Brown University include Kurt D. Pennell, Soon-Mi Kim, Matthew J. Woodcock, and Andre Gomes.

Members at Columbia University include Gary W. Miller, Randolph R. Singh, Sophie Thuault-Restituito, Paula Ralph-Birkett, Paolo Reho, Vrinda Kalia, Carolina Duarte Hospital, Yuki Mizuno, Antonin Padioleau, Renu Nandakumar, Brooklynn R. McNeil, Saurabh Dubey, Hanisha H. Udhani, Vidhu V. Thaker, Luis Gomez, Emma Di Laura, Kimberly Palaguachi, Serge Cremers, Alex Lyashchenko, Ramesh Rodda, Mathilde LaCroix, Alexa De Jesus, Keely Fuller, Merilyn Xie, Fernanda Sanchez de Ovando, George Hripcsak, Xinzhuo Jiang, Thomas Falconer, Karthik Natarajan, Hsin Yi Chen, and Tara Anand. Members at Emory University include Dean P. Jones, Young-Mi Go, Zack Jarrell, Choon Lee, Ho Young Lee, Jennifer Jeon, Jaclyn Weinberg, Michael Orr, Sami Teeny, ViLinh Tran, Bill Liang, Douglas I. Walker, Mattie Braselton, Ronnald D. Smith, Catherine E. Mullins, Karthikeyan B. Shanmugam, Maria Cardelino, Samyukta Sah, Aryan Patel, Xin Hu, and Boris Minasenko. Members at Harvard University include Chirag J. Patel, Nichole Parker, Braden T. Tierney, Sivateja Tangirala, and Shakson Isaac. Members at the Jackson Laboratory include Shuzhao Li, Joshua M. Mitchell, Tracy Smith, Elizabeth Aiken, Miao Yu, Jasmine Chong, Yi Li, Michael Gargano, Yuanye Chi, and Francisco Castellanos. Members at the Mayo Clinic include Konstantinos N. Lazaridis, Arjun P. Athreya, Yogish C. Kudva, Robert Vierkant, Michelle Bublitz, Lorelei Bandel, Kristine Tree, Brittany Burnap, Jennifer Rud, Leila Jones, Nate Erwin, Blake Clermont, and Rochelle Fabian.

